# Calcium stress during non-ureolytic biomineralization drives metabolic adjustments rather than detoxification in *Solibacillus silvestris*

**DOI:** 10.64898/2026.12.17.774734

**Authors:** Michael Seidel, Terisha Banepali, Susanne Gebhard

## Abstract

Microbially induced carbonate precipitation (MICP) is a widespread biogeochemical process with emerging applications in bio-based alternatives to cementitious materials, yet its non-ureolytic routes remain poorly understood at the molecular level. Here, we dissected the metabolic basis of non-ureolytic MICP in the efficient biomineralizing isolate *Solibacillus silvestris* CGN12, which couples acetate catabolism to calcium carbonate formation.

Transcriptome analysis of cells exposed calcium revealed a stress response affecting about two thirds of the genome, dominated by a shift from anabolism to catabolism and energy conservation, but no apparent induction of calcium detoxification systems. Gene deletion and transcriptional reporter analyses identified the AMP-forming acetyl-CoA synthetase AcsA as the main acetate-activating enzyme, as its loss reduced growth and mineralization. While the remaining acetyl-CoA synthetases appeared to only have minor roles during the chosen experimental conditions, partial functional redundancy was seen for a succinyl-CoA:acetate CoA transferase for growth but not for precipitation. Experimental evolution under stepwise increasing calcium concentrations yielded five independent lineages, all carrying mutations in the global metabolic regulator CodY, whose S226T variant acted as a gain-of-function repressor. This strain showed improved growth at a high calcium level, albeit without altering precipitation rate or yield. These results indicate that biomineralization is likely set by acetate metabolic rate but not active calcium detoxification, and that calcium tolerance and MICP are decoupled traits that may each need to be considered independently in engineering of optimized strains.

## Introduction

The precipitation of carbonate minerals is one of the oldest and most widespread biogeochemical processes on Earth. Microorganisms have influenced the carbonate cycle for billions of years, forming stromatolites, microbialites and other carbonate deposits.

Carbonate precipitation by microbes is an ongoing process that can still be observed in soils, marine sediments and hypersaline lakes, among others (Riding 2000; Grotzinger and Knoll 1999; Dupraz et al. 2009). When this precipitation is triggered by microbial metabolism, the process is termed microbially induced carbonate precipitation (MICP). MICP is a common phenomenon and has been reported in phylogenetically diverse bacteria from a broad range of terrestrial, marine and aquatic settings, including highly saline, alkaline and nutrient-limited habitats (Boquet et al. 1973; Castanier et al. 1999; Anbu et al. 2016). The underlying principle is chemically simple: biological activity raises the saturation state of carbonate, either by increasing the pH or by releasing more carbonate, and in a calcium-rich environment thereby shifts the equilibrium towards solid CaCO₃ (Hammes and Verstraete 2002; Zhu and Dittrich 2016; Hoffmann et al. 2021). The resulting mineral phase is typically calcite, although aragonite and vaterite can also form (Anbu et al. 2016).

MICP has attracted considerable attention for biotechnological applications, for example in engineered living materials, as the resulting mineral can fill pores, bind grains and seal cracks (Heveran et al. 2020). It has the potential to serve as a bio-based alternative to conventional cement and grouting agents for soil stabilization, self-healing concrete, erosion control and the restoration of porous building materials (DeJong et al. 2010; Jonkers et al. 2010; Seifan and Berenjian 2019; Jia et al. 2026). Although the development of MICP-based applications is advancing rapidly, the understanding of the underpinning molecular pathways is still quite limited. Most studies and applications focus on ureolytic MICP, where bacteria producing the enzyme urease cause a strongly alkaline pH shift that leads to CaCO_3_ precipitation. However, this pathway relies on the supplementation of urea and also creates toxic ammonia as a byproduct, which is not favourable for application (Erdmann and Strieth 2022). Additionally, while biomineralization is very widespread among bacteria, it was shown that only a small subset of environmental isolates produce urease, hinting at a vast, mostly unexplored potential in non-ureolytic bacteria (Reeksting et al. 2020).

Generally, non-ureolytic MICP is thought to be driven by respiratory pathways, where bacteria metabolize organic substrates and produce CO_2_, e.g. through aerobic respiration or denitrification. This raises the total dissolved inorganic carbon (DIC) content in the cell’s environment, which then can precipitate as calcium carbonate when enough calcium ions are provided. Among others, these metabolic MICP pathways include the oxidation of organic compounds (Hoffmann et al. 2021). In addition to respiration-based metabolism, photosynthesis has also been reported to drive biomineralization (Jansson and Northen 2010). MICP also has been speculated to be a detoxification strategy to maintain the physiological calcium balance in the cell when the bacteria are faced with high calcium levels in their environment (Hammes and Verstraete 2002; Seidel et al. 2025), possibly explaining why so many bacteria are capable of biomineralization. It therefore has been proposed that formation of insoluble mineral might be an active process by the cells to remove excess calcium ions from solution (Barabesi et al. 2007; Hammes and Verstraete 2002). Whether active calcium export contributes to MICP, to our knowledge, has not yet been tested experimentally. Taken together, non-ureolytic MICP is considerably more complex than its ureolytic counterpart and requires more detailed mechanistic study.

We recently reported *Solibacillus silvestris* CGN12 as an efficient non-ureolytic MICP strain, capable of precipitating almost all available soluble calcium to calcium carbonate within a short timeframe (Seidel et al. 2025). Its MICP activity was directly linked to the availability of acetate as the main carbon source, and genomic analyses revealed an unusual set of acetate-related genes in this organism: While the typical bacterial enzymes phosphotransacetylase and acetate kinase were lacking in this organism, we identified an ADP-forming acetyl-CoA synthetase (ACS) more commonly found in archaea (Schmidt and Schönheit 2013), in addition to two genes encoding the canonical AMP-forming ACS. The gene encoding the ADP-ACS was found by RT-qPCR analysis to be upregulated upon a calcium stimulus, suggesting a physiological link between the calcium response and acetate metabolism (Seidel et al. 2025).

To test whether this link is causal, we here dissected the metabolic processes underlying non-ureolytic MICP in *S. silvestris*, covering both acetate catabolism and the calcium response. Transcriptomic analysis revealed that high-calcium MICP conditions trigger a severe stress response affecting approximately two thirds of the genome, identifying a global shift of the metabolism but no specific calcium detoxification mechanisms. Deletion strains lacking specific acetate-activating enzymes revealed AcsA as the main ACS in *S. silvestris*, which was found to be necessary for optimal growth and biomineralization. Furthermore, combination of deletion strains with transcriptional reporter assays showed compensatory effects between the multiple acetate-activating enzymes. Using a directed evolution approach selecting for increased calcium resistance, we identified variations of the global metabolic regulator CodY as the common outcome. Curiously, the selected outcome strain showed a growth advantage only during high-calcium conditions and unchanged MICP activity, suggesting that calcium tolerance and MICP are decoupled processes.

## Results

### Calcium exposure triggers a transcriptome-wide shift from anabolism to catabolism

To gain molecular insight into how cells respond to MICP conditions, we compared the transcriptomes of cells that had been exposed to either 75 mM calcium nitrate or left untreated for 15 min. This concentration and short exposure time were chosen because growth was not yet impaired (Fig. S1). Higher calcium concentrations or longer exposure resulted in growth inhibition, which would be likely to cause secondary effects in gene expression unrelated to calcium, potentially confounding data interpretation.

In this analysis, 32% (1377) of all genes were significantly upregulated compared to untreated cells, while 30% (1322) were significantly downregulated (Figure S2). Broadly, GO- and KEGG-pathway analyses identified a shift away from biosynthetic and energy-consuming processes: anabolism (ribosomes, amino acid and vitamin biosynthesis), chemotaxis, oxidative phosphorylation, and proton transmembrane transport were strongly downregulated (Figure 1a,b). In contrast, genes encoding degradative programmes (oxidoreductases, aromatic compound degradation), catabolism of fatty acids and amino acids, glycolysis/gluconeogenesis, and membrane-associated genes were among the most upregulated (Figure 1a,b). Moreover, the 60 most upregulated genes (at least 59-fold increased expression) contained six genes annotated as general stress response proteins (Table S3), consistent with a broad response of the cells to calcium exposure.

**Figure 1.**
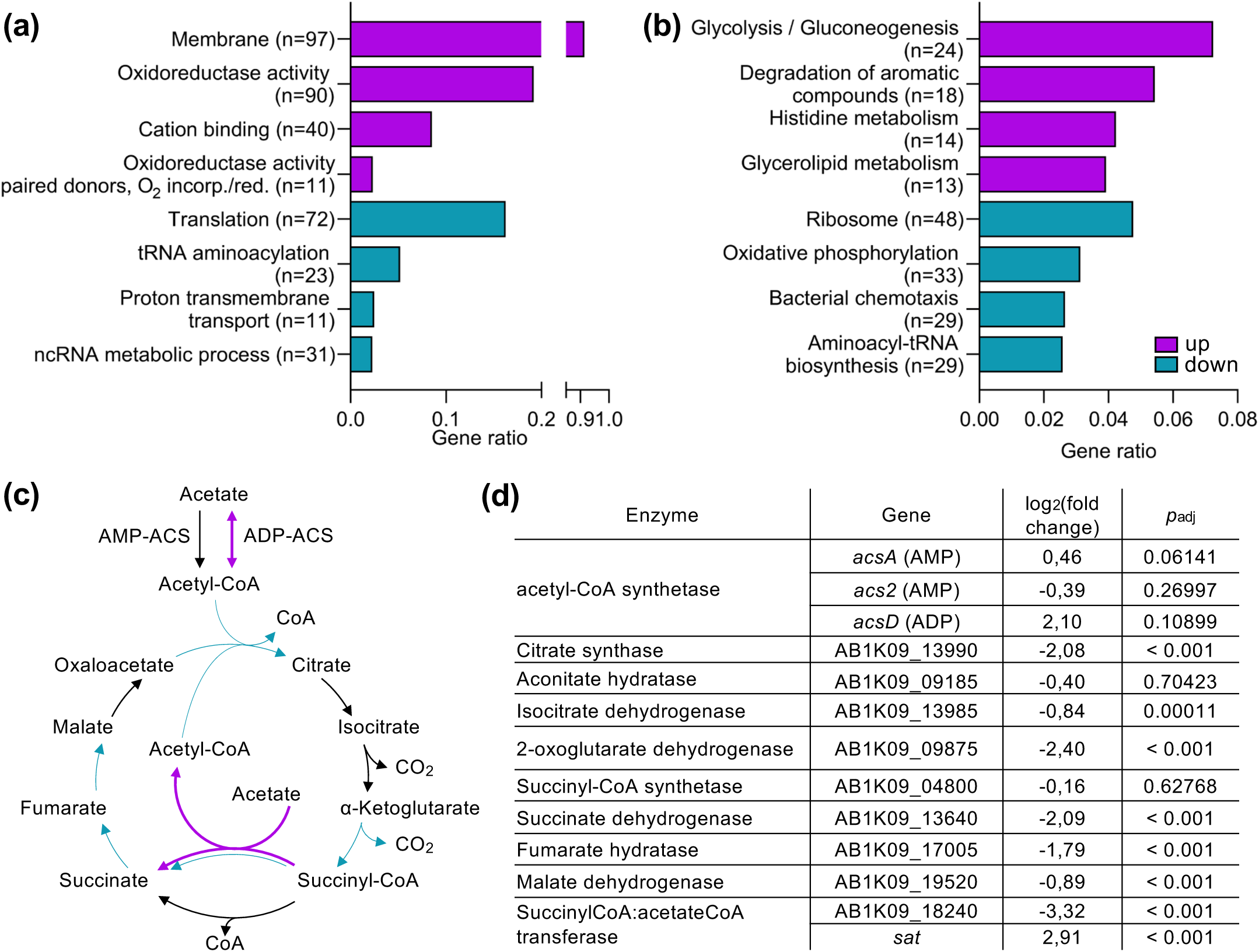
Functional enrichment of calcium-responsive genes in *S. silvestris.* Transcriptome comparison of cells exposed to 75 mM calcium nitrate for 15 min vs the untreated control. Genes were analyzed separately for upregulated (purple) and downregulated (teal) gene sets. (a) Gene Ontology and (b) KEGG pathway enrichment. The four most significant, non-redundant terms per direction and category are shown. Numbers in brackets indicate the gene count per term. (c) Illustration of enzymes involved in the TCA cycle, with detailed description in the table. Purple thick arrows: upregulated, teal thin arrows: downregulated genes, black arrows: no change. (d) List of genes to the reactions shown in (c). For each enzymatic step, the gene (gene name or locus tag), log_2_(fold change) and *p*_adj_ values from the transcriptome analyses are shown.

Building on the proposed model for non-ureolytic MICP (Hammes und Verstraete 2002), we had expected to find an induction of calcium efflux systems. However, the only gene with homology to calcium exporters that showed a significant expression change was *yloB* (Table S4), which we already had observed to be significantly up-regulated upon calcium stress in an earlier RT-qPCR experiment (Seidel et al. 2025). This gene encodes a sporulation-specific Ca^2+^ transporter rather than a detoxification system (Seidel et al. 2026), suggesting that the cells broadly reacted to stress but that this did not involve attempts at active calcium efflux. Instead, the transcriptomic data indicated that calcium exposure triggered a pronounced stress response, coupled to a major metabolic reorganisation from anabolism to catabolism and energy conservation.

The key metabolic pathway driving MICP in *S. silvestris* is catabolism of acetate, and we had previously seen from RT-qPCR analysis that two ACS encoding genes (*acsA* and *acsD*) showed higher expression after calcium exposure (Seidel et al. 2025). In the whole-cell transcriptomics analysis, the TCA cycle showed heterogeneous expression changes: genes encoding citrate synthase, 2-oxoglutarate dehydrogenase, succinate dehydrogenase, and fumarate hydratase were reduced ∼3.5–5.3-fold, whereas genes encoding aconitate hydratase and succinyl-CoA synthetase remained unchanged (Figure 1c,d). Of the acetate activating enzymes, the two AMP-forming ACS encoding genes *acsA* and *acs2* each varied mildly by ∼1.3-fold and without statistical significance, whereas the ADP-forming ACS encoded by *acsD* showed a ∼4.3-fold increase. While the latter also did not reach statistical significance, this result was consistent with the earlier RT-qPCR results (Seidel et al. 2025). In addition to the three ACS enzymes, *S. silvestris* encodes two succinyl-CoA:acetate CoA-transferases, which can also activate acetate to acetyl-CoA. Intriguingly, the two encoding genes showed strongly opposing regulation (∼7.5-fold up for AB1K09_09305, from here SAT, vs. ∼10-fold down for AB1K09_18240) (Figure 1c,d).

### AcsA is the main acetate-activating enzyme for growth and mineralization, with partial redundancy among ACS and SAT pathways

Because of the central role of acetate metabolism in MICP and the differential response of the genes encoding the many acetate activating enzymes of *S. silvestris*, we next decided to dissect the relative contributions of the three ACS enzymes and the strongly upregulated succinyl-CoA:acetate CoA-transferase. These enzymes sit at the entry point of acetate into the TCA cycle and were therefore the most likely regulation steps linking acetate metabolism and the calcium stress response. To this end, we first generated in-frame deletions of the four genes individually and determined the growth rate of the resulting strains in YA medium containing 100 mM sodium acetate. While all strains still showed robust growth, this analysis revealed that the loss of the AMP-forming AcsA lead to a 17% reduced growth rate, while all other single deletions had a growth rate similar to WT (Figure 2a, Figure S3). To analyse any effects across all growth phases over 24 h, we additionally quantified the area under the curve (Figure 2b). The AUC largely mirrored the growth rate phenotype: Δ*acsA* showed a slight but significant reduction (12% below WT), whereas Δ*acs2*, Δ*acsD* and Δ*sat* were not affected.

**Figure 2.**
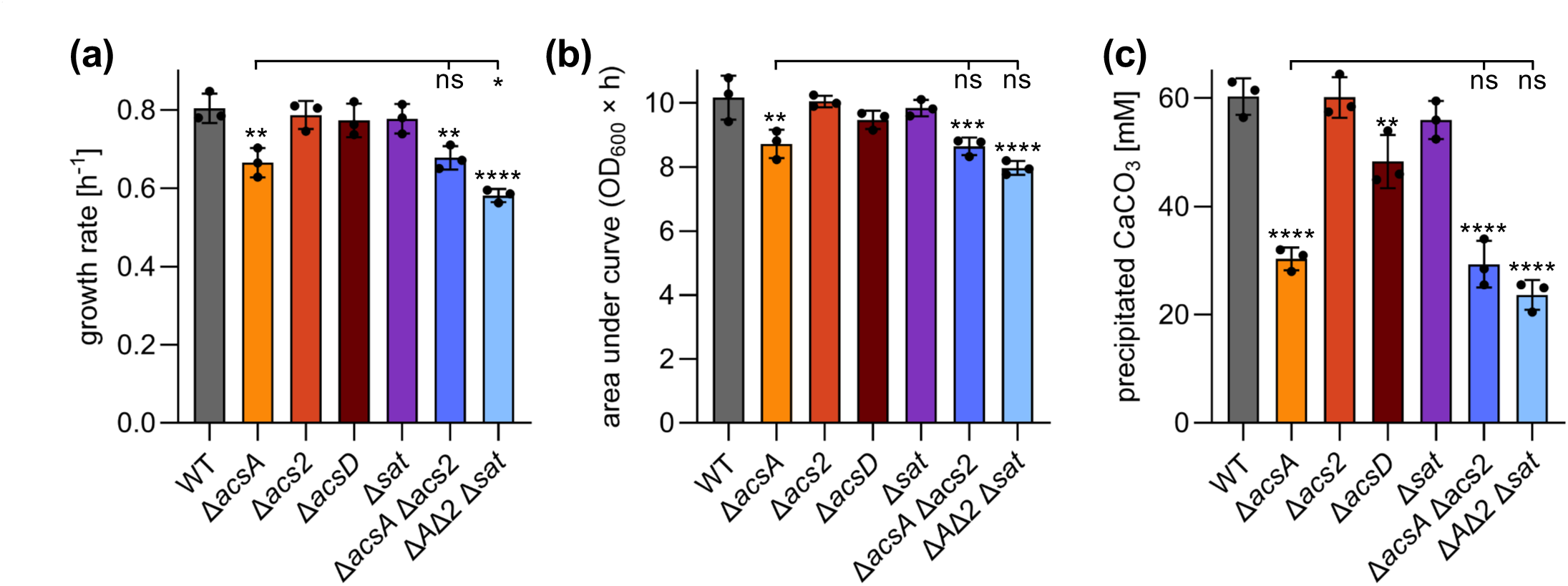
Growth and MICP analyses in acetate-activating enzyme mutants. (a) Growth rate of the indicated strains grown in YA medium. (b) AUC of the indicated strains after 8 h of growth in YA medium. (c) Precipitated calcium carbonate of indicated strains after growth in YAC medium for 72 h, when the calcium carbonate precipitate was harvested and quantified. Bars depict the mean, error bars are the SD, and individual data points of independent triplicate experiments are shown as black symbols. Each strain was compared with WT and, additionally, the Δ*acsA* Δ*acs2* and Δ*acsA* Δ*acs2* Δ*sat* strains were also compared to the ΔacsA single deletion strain, by ordinary one-way ANOVA followed by Dunnett’s multiple-comparison test. Adjusted p values are indicated as * p < 0.05, ** p < 0.01, *** p < 0.001 and **** *p* < 0.0001; unmarked comparisons were not statistically significant (ns).

As *S. silvestris* encodes several routes for acetate activation to acetyl-CoA, it was possible that individual genes might compensate for one another, leading to the mild or absent effects on growth of the single gene deletion strain. Therefore, we generated a Δ*acsA* Δ*acs2* double deletion and a Δ*acsA* Δ*acs2* Δ*sat* triple deletion strain. The Δ*acsA* Δ*acs2* strain displayed a similar growth rate and AUC to the Δ*acsA* single deletion strain, showing that Acs2 activity did not compensate for loss of AscA. In contrast, the Δ*acsA* Δ*acs2* Δ*sat* triple deletion strain showed further reduced growth compared to Δ*acsA* single deletion (13% reduction by growth rate, 10% by AUC), amounting to 28% growth rate and 20% AUC reduction compared to WT (Figure 2a,b). Hence, SAT activity appeared to partially compensate for the loss of the AMP-forming ACS activity. Taken together, growth of all deletion strains was only moderately affected, with growth rates and AUC values at most 30% below WT, indicating that the individual acetate-activating routes are largely dispensable for heterotrophic growth in YA medium.

To test whether the growth phenotypes of the deletion strains translated to differences in their MICP activity, we next determined the precipitate yields after 72 h. Here, we observed that the Δ*acsA* strain formed significantly less mineral precipitate than WT (30.3 ± 2.1 mM and 60.3 ± 3.4 mM, respectively; Figure 2c). Deletion of *acs2* or *sat* did not impair mineralization (60.1 ± 3.8 mM and 55.9 ± 3.5 mM, respectively), consistent with their lack of a growth defect. Interestingly, Δ*acsD* showed reduced MICP activity (48.3 ± 4.9 mM), despite showing WT like growth characteristics, but potentially consistent with the observed increase in gene expression in the presence of calcium. The Δ*acsA* Δ*acs2* double deletion strain again behaved like the Δ*acsA* single mutant (29.3 ± 4.3 mM), while the Δ*acsA* Δ*acs2* Δ*sat* triple deletion strain precipitated the least mineral of all strains tested (23.6 ± 2.8 mM), although this decrease was not statistically different from the Δ*acsA* single mutant. In summary, these results demonstrate that SAT partially compensates for the loss of the AMP-forming ACS in growth, but this compensation played at best a minor role in mineral precipitation.

### Expression of acetate activating enzymes is partially growth-phase dependent and confirms compensatory effects

To get more detailed insights into how the individual genes are regulated during growth on acetate, we fused the predicted promoter regions of *acsA*, *acs2*, *acsD* and *sat* to *sfGFP* to generate plasmid-based transcriptional reporters. Single-cell fluorescence was quantified by flow cytometry during exponential and stationary growth phase in YA medium, based on previous observations that some of the acetate in this medium was only consumed after optical density had plateaued (Seidel 2025). GFP-positive cells were assigned to either low or high fluorescence intensity categories (Figure S4). We observed that all four promoter reporters showed activity in both growth phases (Figure 3). However, the reporter for the main ACS enzyme, P*_acsA_*, displayed the strongest overall activity. Moreover, it responded to growth phase: in exponential phase, 54.7 ± 17.0% and 41.4 ± 17.9% showed a low or a high GFP signal, respectively, while in stationary phase almost all cells shifted to a high signal (97.3 ± 1.9%; Figure 3). This indicated that P*_acsA_* is most active in stationary phase, consistent with the aforementioned continuation of acetate consumption following entry into stationary phase, and in line with previous observations for its homolog in *B. subtilis* (Grundy et al. 1994). In contrast, P*_acs2_*, P*_acsD_* and P*_sat_* showed a low signal in both phases (≥ 94.9% of cells; Figure 3).

**Figure 3.**
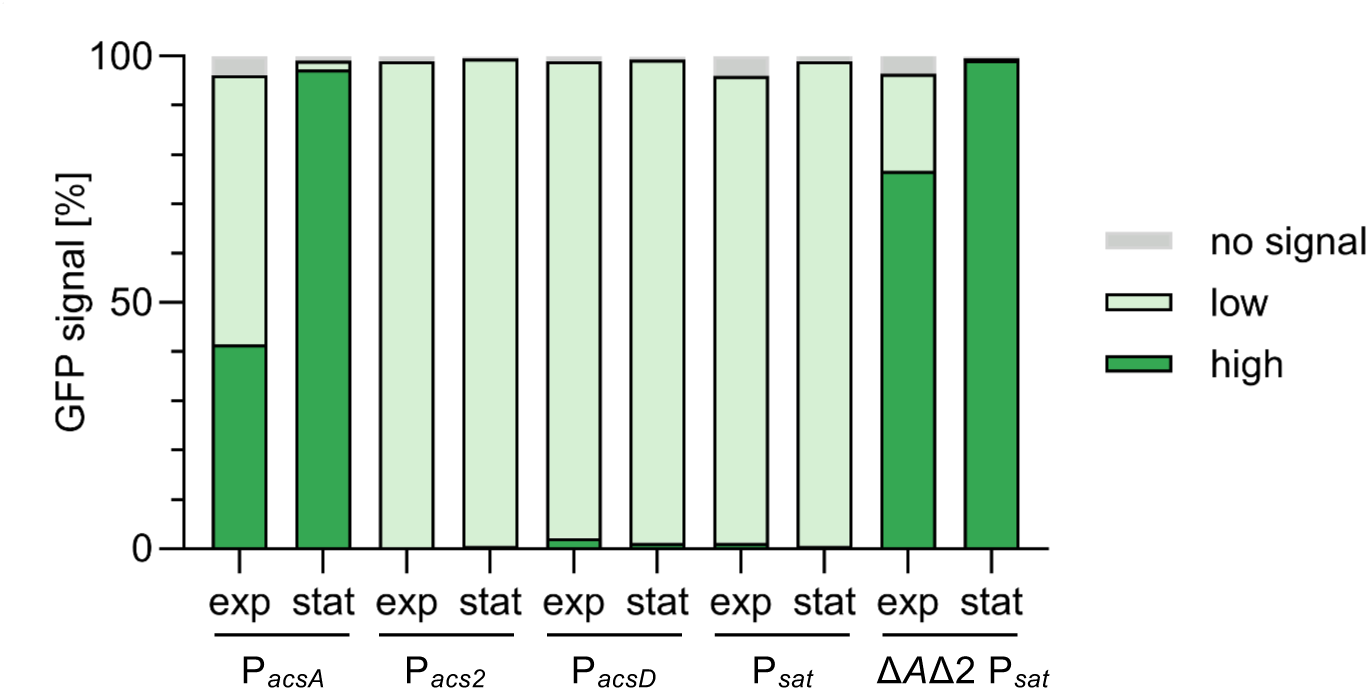
Phase-dependent promoter activity of acetate-activating genes. Flow-cytometric quantification of sfGFP fluorescence in cells grown to exponential or stationary phase under the control of the indicated promoters. All constructs were analyzed in an otherwise WT background, P_sat_ was additionally tested in the Δ*acsA* Δ*acs2* strain. Bars show the proportions of cells assigned to the low, high and no-signal gates and represent the mean of three biological replicates, for P_acsA_ seven biological replicates.

As our previous growth experiments had suggested compensatory effects of SAT in the Δ*acsA* Δ*acs2* strain, we next tested P*_sat_* activity in this strain. Indeed, P*_sat_* was significantly more active in this genetic background compared to WT and switched to a P*_acsA_*-like, stationary-phase-shifted expression pattern (Figure 3), supporting an active compensation mechanism in the strains lacking AMP-forming ACS activity.

### Directed evolution under increasing calcium levels selects for *codY* mutations

*S. silvestris* was shown here and previously to be severely stressed and growth inhibited in high-calcium MICP conditions (Seidel et al. 2026). This limits performance in applications that require high calcium concentrations, necessitating a better understanding of the mechanisms that could allow improved calcium tolerance of the bacterium. Transcriptome analysis had not revealed a clear calcium-specific response beyond general metabolic adjustments. We therefore turned to an experimental evolution approach to generate mutants that could cope better with an increased calcium concentration. To this end, we grew five independent cultures of the wild type in stepwise increasing calcium acetate concentrations, starting from 100 mM and ending at 600 mM. At the end, we obtained five independent evolved clones, one from each line of experimentation, that were named EVO1 to EVO5. All showed similar growth rates and grew to similar final optical densities when cultured without calcium, although EVO1 had a slighltly reduced growth rate (Figure 4a,b, Figure S5). Importantly, all showed robust growth in media containing 600 mM calcium acetate, where the WT did not grow at all (Figure 4c).

**Figure 4.**
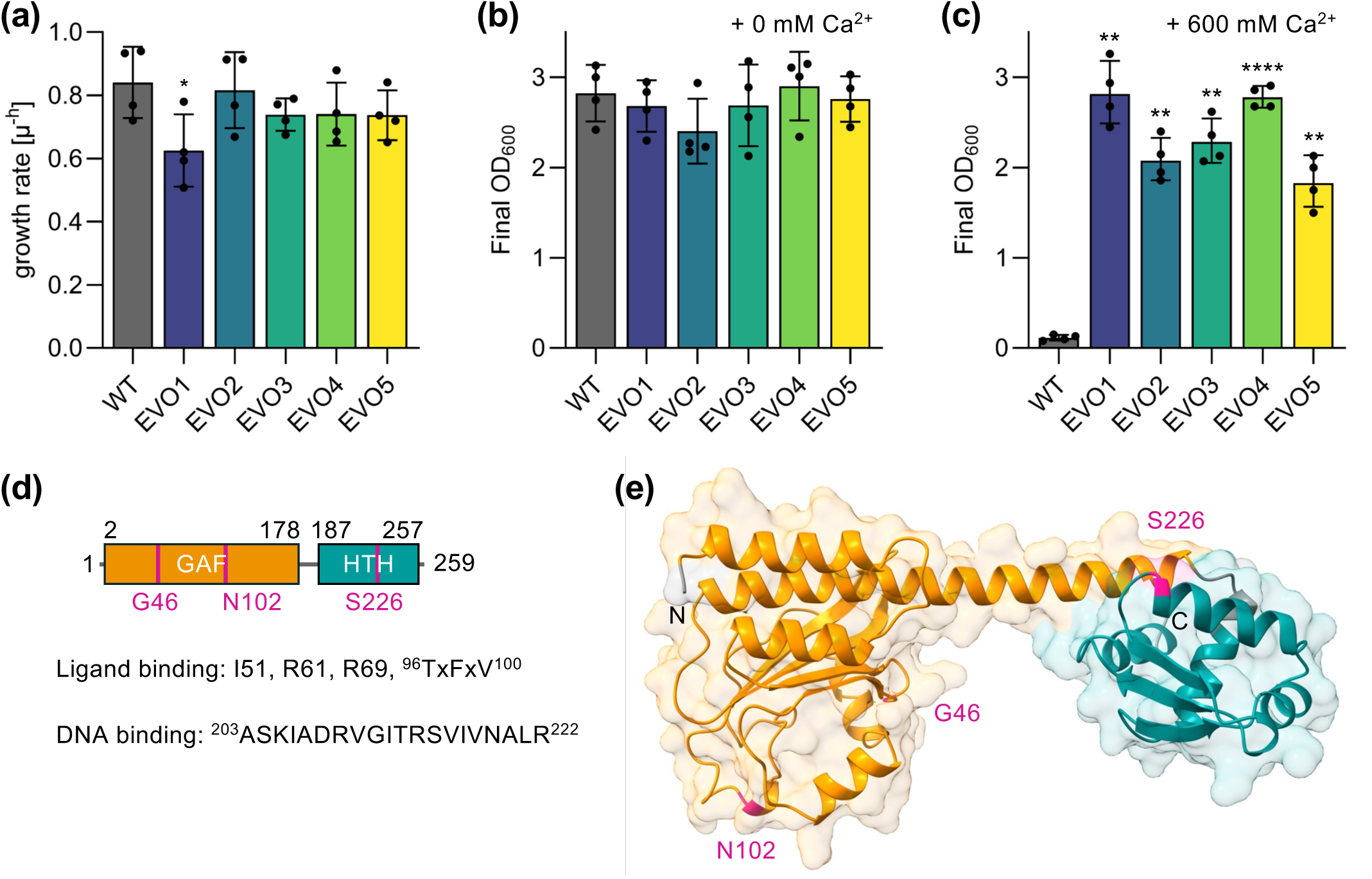
Growth and calcium tolerance of the evolved strains and CodY structure. Growth rate (a) and final OD_600_ (b, c) of WT and the five evolved strains. Cultures were grown in YA medium supplemented with 100 mM sodium acetate (a, b) or with 600 mM calcium acetate (c). Growth rates were calculated from the exponential phase; final OD_600_ was measured after 24 h. Bars represent means, error bars represent SD and symbols show individual data from four biological replicates. Each strain was compared with WT by ordinary one-way ANOVA followed by Dunnett’s multiple-comparison test. Variances were homogeneous in (a) and (b) but not in (c), where Welch's ANOVA with Dunnett’s T3 was applied. Adjusted P values are indicated as * *p* < 0.05, ** *p* < 0.01 and **** *p* < 0.0001; unmarked comparisons were not statistically significant. (d) Domain architecture of CodY, with the GAF domain (orange) and the helix-turn-helix domain (teal). Substituted residues are indicated in magenta and are labelled with the WT residues. Residues directly involved in ligand or DNA binding in the *B. subtilis* homolog are listed below the schematic. (e) Structure prediction was generated by AlphaFold3 (Abramson et al. 2024) and visualized using ChimeraX (Meng et al. 2022), with the GAF domain (orange) and the helix-turn-helix domain (teal) and positions of the substituted residues (magenta). The protein’s N- and C-termini are labelled.

Whole genome sequencing revealed that the five independent strains showed a total of 13 different mutations in coding regions and four different mutations in intergenic regions. The number of mutations per strain ranged from one mutation in strain EVO5 to seven mutations in strain EVO1 (Table 1). The intergenic mutations mapped upstream of genes encoding gyrase subunit A, tRNA-Ile and a lipoteichoic acid synthase. Among the mutations affecting coding regions, three mapped to genes encoding putative regulatory proteins, three with a cell envelope related function, a transposase, the large subunit of an acetolactate synthase, a metallo-β-lactamase superfamily protein, and two hypothetical proteins with no predicted domains. Each of these mutations occurred in only one of the evolved lines, with no clear pattern of common functionality or common adaptive properties becoming apparent.

**Table 1:**
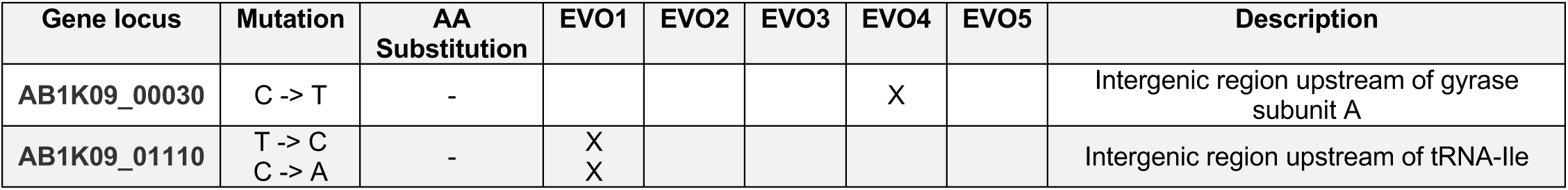
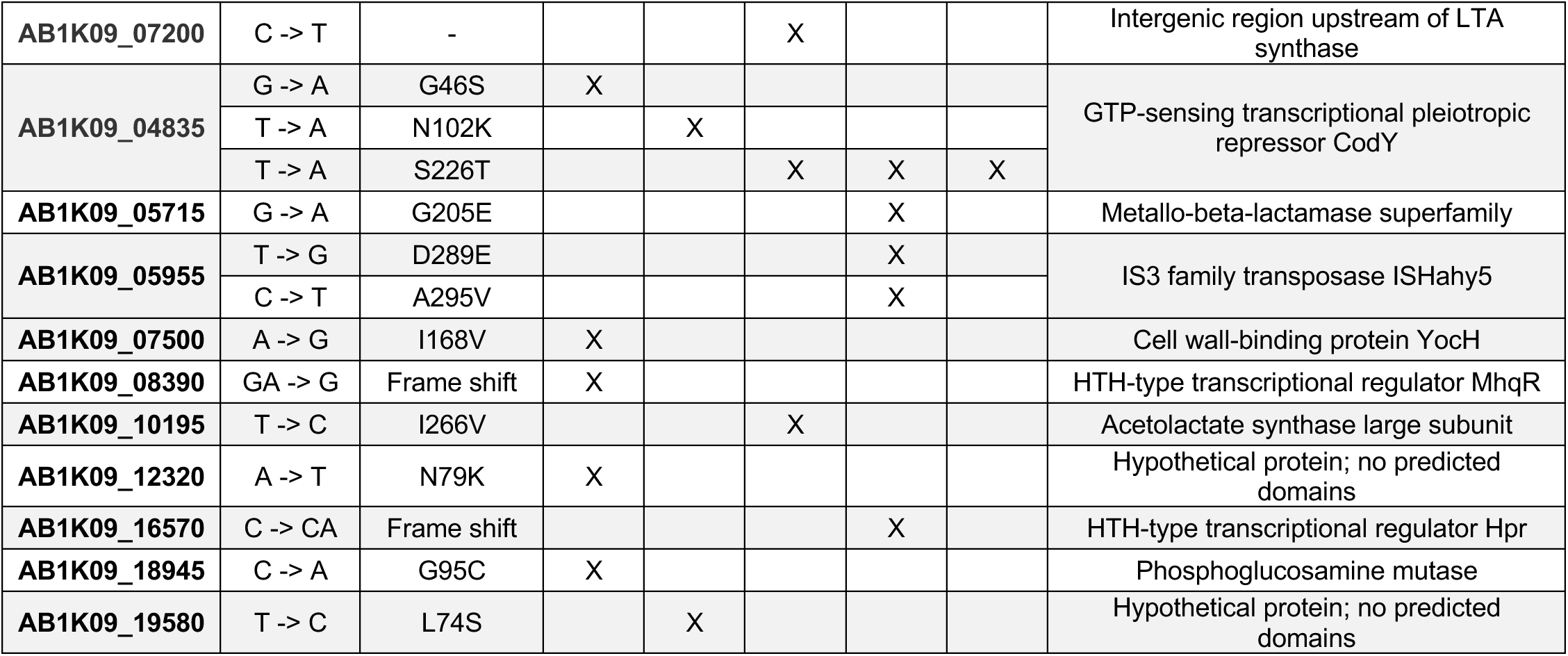
Overview of the experimentally evolved strains and their respective mutations.

| **Gene locus** | **Mutation** | **AA Substitution** | **EVO1** | **EVO2** | **EVO3** | **EVO4** | **EVO5** | **Description** |
|---|---|---|---|---|---|---|---|---|
| **AB1K09_00030** | C -> T | - |  |  |  | X |  | Intergenic region upstream of gyrase subunit A |
| **AB1K09_01110** | T -> C<br>C -> A | - | X<br>X |  |  |  |  | Intergenic region upstream of tRNA-Ile |
| **AB1K09_07200** | C -> T | - |  |  | X |  |  | Intergenic region upstream of LTA synthase |
| **AB1K09_04835** | G -> A | G46S | X |  |  |  |  | GTP-sensing transcriptional pleiotropic repressor CodY |
|  | T -> A | N102K |  | X |  |  |  |  |
|  | T -> A | S226T |  |  | X | X | X |  |
| **AB1K09_05715** | G -> A | G205E |  |  |  | X |  | Metallo-beta-lactamase superfamily |
| **AB1K09_05955** | T -> G | D289E |  |  |  | X |  | IS3 family transposase ISHahy5 |
|  | C -> T | A295V |  |  |  | X |  |  |
| **AB1K09_07500** | A -> G | I168V | X |  |  |  |  | Cell wall-binding protein YocH |
| **AB1K09_08390** | GA -> G | Frame shift | X |  |  |  |  | HTH-type transcriptional regulator MhqR |
| **AB1K09_10195** | T -> C | I266V |  |  | X |  |  | Acetolactate synthase large subunit |
| **AB1K09_12320** | A -> T | N79K | X |  |  |  |  | Hypothetical protein; no predicted domains |
| **AB1K09_16570** | C -> CA | Frame shift |  |  |  | X |  | HTH-type transcriptional regulator Hpr |
| **AB1K09_18945** | C -> A | G95C | X |  |  |  |  | Phosphoglucosamine mutase |
| **AB1K09_19580** | T -> C | L74S |  | X |  |  |  | Hypothetical protein; no predicted domains |

Strikingly however, all five strains had obtained mutations in the gene encoding CodY, a global transcriptional regulator of metabolism (Table 1). CodY is known to repress metabolic genes when GTP and branched-chain amino acids (BCAA) are abundant, with repression released upon nutrient limitation, allowing target genes to be expressed (Sonenshein 2005).

*S. silvestris* CodY shares 84% identity and 93% similarity with its homolog in *B. subtilis*. The S226T substitution, found here in three strains, mapped to the helix-turn-helix DNA-binding domain, while two additional substitutions, each present in one evolved strain, occurred in the GAF domain responsible for GTP and BCAA binding. None of the mutated residues corresponded to those directly involved in ligand or DNA binding in *B. subtilis* (Joseph et al. 2005; Levdikov et al. 2006; Levdikov et al. 2017), and RMSD analyses of structural predictions indicated no major structural alterations, with all three variant proteins deviating < 1 Å from the predicted structure of wild-type CodY (Figure 4d,e, Figure S6). Despite several attempts, we were not able to reconstruct the *codY* point mutations in the native locus due to the limited genetic tools available for *S. silvestris*. Therefore, we continued the work with the EVO5 strain. Given this strain solely contained the CodY S226T substitution, we argued that it would allow us to investigate the effect of the evolved CodY variant in the absence of other mutations in the genome.

### The CodY^S226T^ substitution confers a gain-of-function of repressor activity but does not alter biomineralization

As mentioned above, CodY in *B. subtilis* is known to act as a repressor of metabolic genes in nutrient rich conditions. One of its target genes is *acsA* (Molle et al. 2003; Belitsky und Sonenshein 2008), the direct homologue of the main acetate activating enzyme of *S. silvestris.* To understand how the CodY^S226T^ substitution influences the central metabolism of *S. silvestris*, we therefore used the P*_acsA_*-sfGFP reporter from above, again assaying cells from exponential and stationary phase in YA medium. As shown above, in the WT only around 41% of the cells showed a high signal in exponential phase, whereas the reporter showed the highest activity in stationary phase with nearly all cells falling into the high signal intensity group (Figure 5a). This pattern is consistent with a release from CodY repression upon nutrient limitation. In the EVO5 mutant, overall promoter activity was considerably lower and the growth phase-dependent increase of P*_acsA_* was abolished, with the proportion of cells in the two fluorescence intensity categories staying similar between both phases (11% high, 82% low in exponential vs. 5% high, 86% low in stationary) (Figure 5a). Together, these data imply that the S226T substitution enhanced the repressor activity of CodY, leading to overall lower and less growth phase-responsive expression of *acsA* and presumably also the other CodY-target genes.

**Figure 5.**
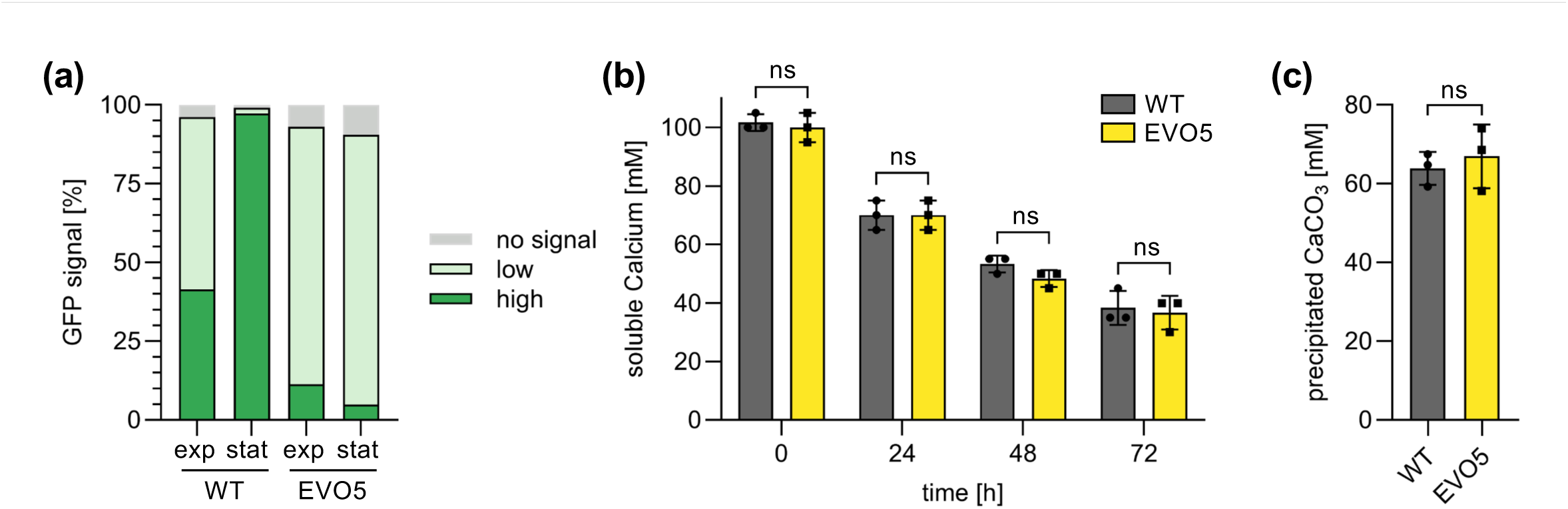
The EVO5 strain remodels P_acsA_ regulation but does not improve MICP efficiency. (a) Quantification of sfGFP signal intensities. Cells were cultivated to the exponential or stationary growth phase as indicated. The proportion of GFP-positive cells was quantified by flow cytometry. Data represent the mean of four biological replicates for EVO5 and seven for WT. (b) Measurement of the remaining soluble calcium concentration in YAC medium at the indicated time points. (c) Precipitated calcium carbonate of indicated strains after growth in YAC medium for 72 h, when the calcium carbonate precipitate was harvested and quantified. For (b) and (c), bars depict the mean, error bars are the sd of the mean and individual data points of independent triplicate experiments are shown as black symbols. No significant (ns) differences between the WT and EVO5 were observed in a Student’s t-test.

Next, we investigated whether the altered metabolic activity and increased calcium tolerance of EVO5 led to altered MICP activity. To this end, we let the bacteria mineralize soluble calcium over a three-day period, while measuring the remaining soluble calcium concentration every 24 h as well as the total formed mineral precipitate at the end of the experiment. We observed that both WT and EVO5 reduced the concentration of soluble calcium at a similar rate with no significant difference. Both also formed nearly the same total amount of mineral (∼ 64 mM for WT and ∼ 67 mM for EVO5, with no statistically significant difference) over the analysed time (Figure 5b,c). Thus, the metabolic remodelling likely resulting from the CodY^S226T^ substitution that enabled calcium tolerance in EVO5 did not appear to affect MICP activity.

## Discussion

The precipitation of calcium carbonate minerals by bacteria is a striking example of how microbial metabolism can shape the environment, and it has therefore attracted a lot of attention for biotechnological application (Heveran et al. 2020; Jia et al. 2026; Fahimizadeh et al. 2022). Most applications to date rely on ureolytic MICP, which has many drawbacks as it produces toxic byproducts and requires the supplementation of urea, while applications of non-ureolytic MICP are still limited by little knowledge of the underpinning metabolic processes. Recently, the environmental isolate *S. silvestris* CGN12 was reported to be highly efficient in non-ureolytic biomineralization, converting almost all supplied soluble calcium into mineral within less than a week when acetate was supplied as a carbon source (Reeksting et al. 2020; Seidel et al. 2025). To gain further understanding of the metabolic processes, particularly the interplay between the calcium response and acetate catabolism, this study used a combination of transcriptomic and genetic analyses as well as experimental evolution to dissect the basis of non-ureolytic MICP in this organism.

A long-standing idea in the field is that MICP may serve as a detoxification mechanism, in which the cells remove excess and toxic calcium ions by precipitating them as insoluble minerals (Boquet et al. 1973; Hammes and Verstraete 2002; Barabesi et al. 2007). This idea appears intuitive, as calcium is abundant in many environments, but interferes with membrane integrity, nucleic acid and protein function, which the microbes have to cope with (Dominguez 2004; Melcrová et al. 2016; Rosch et al. 2008). Our transcriptomic data now provide a direct experimental test of this hypothesis. Based on the hypothesis that active calcium export is part of the MICP response, we had expected to find calcium export systems among the induced genes. Surprisingly, however, the only gene with changed expression and homology to calcium transporters was *yloB*, which encodes a sporulation-specific transporter that was shown to be dispensable for biomineralization (Seidel et al. 2026).

Instead, the dominant response was a genome-wide stress pattern affecting roughly two-thirds of all genes, with a pronounced shift from anabolism to catabolism and energy conservation. The induction of a sporulation-associated transporter is consistent with this interpretation: The cells respond to calcium as a general stressor rather than by inducing a dedicated export response.

The non-ureolytic route in *S. silvestris* achieves mineral formation through CO₂ production from acetate, which places the metabolic bottleneck of MICP in central carbon metabolism. Our gene deletion analyses identify acetate activation as that bottleneck. AcsA, one of two AMP-forming acetyl-CoA synthetases, was found to be the dominant entry point under the chosen conditions. Its loss reduced both growth and, more strongly, mineralization, whereas single deletions of *acs2*, *acsD* or *sat* had little effects on either parameter. The observation that a Δ*acsA* Δ*acs2* Δ*sat* strain showed considerably reduced growth compared to each of the single mutants, while mineralization was not significantly further impaired, indicates partial functional redundancy at the level of growth but not of precipitation. An important point to consider is that growth on acetate requires acetyl-CoA for both energy generation and biomass production, whereas mineralization requires continued oxidation of acetate to CO₂ to sustain production of DIC. In this context, the presence of an ADP-forming ACS is notable. ADP-ACS conserves energy in the acetyl-CoA bond with a single ATP (Schmidt and Schönheit 2013), whereas AMP-forming ACS requires two ATP equivalents. In *S. silvestris*, the ADP-ACS encoding gene was upregulated under calcium exposure, although not statistically significant in the transcriptome data presented here, but consistent in prior RT-qPCR analysis (Seidel et al. 2025). A shift towards the more energy-efficient activation route for acetate could fit the overall picture of energy conservation under stress. Acetate catabolism for energy generation would also lead to increased DIC, which might explain the reduction in MICP yield of the Δ*acsD* strain, even though growth was largely unaltered compared to WT (Fig. 2). Moreover, the strong but opposing regulation of the two succinyl-CoA:acetate CoA-transferases, the stationary-phase increase in *acsA* promoter activity, and the compensatory activation of the *sat* promoter in the Δ*acsA* Δ*acs2* background, all point to a flexible acetate activation network in *S. silvestris*.

We aimed to generate a more calcium-tolerant strain via a stepwise increase in calcium concentration in the growth medium, and obtained five independent, calcium-adapted lineages. All five strains had acquired mutations in the global metabolic regulator CodY, three of which showed the identical S226T substitution in the DNA-binding domain. This parallel but independent evolution is a strong indicator for a genuine selective advantage rather than random genetic drift. In *B. subtilis*, CodY adjusts the expression of many metabolic genes, for example *acsA*, in response to nutrient availability (Molle et al. 2003; Belitsky and Sonenshein 2008). Here, the S226T variant in *S. silvestris* showed a gain-of-function behaviour, where the *acsA* promoter activity overall was lower than in WT and no longer increased in stationary phase. Even though the affected residue is not directly involved in DNA binding in the *B. subtilis* homolog (Joseph et al. 2005; Levdikov et al. 2006; Levdikov et al. 2017), the substitution in the DNA binding domain likely leads to a modulation either of CodY DNA binding affinity or of the ability to release the target promoter in response to changes in the ligand-binding GAF domain. The resulting phenotype of increased calcium tolerance is therefore likely the result of an adapted and likely slowed central metabolism, which may render the cells less susceptible to the general toxic effects of high calcium concentrations.

Interestingly, for biomineralization, the calcium-adapted EVO5 clone showed unaltered performance, both in terms of speed and final yield. These data show that increased calcium tolerance is not directly linked with improved mineral formation in *S. silvestris*.

Taken together, our findings suggest that non-ureolytic MICP in *S. silvestris* is almost exclusively driven by carbon metabolism, and that the amount of mineral formed depends on the ability to catabolise acetate, but apparently not on active calcium detoxification processes. Instead, the high calcium level during MICP induces a broad stress response in the bacteria and a reorganization of their metabolism. Mineral formation and calcium tolerance therefore appear to be two separate traits in *S. silvestris*, which likely will have to be considered separately for optimised MICP activity.

The study presented here therefore changes how MICP should be conceptualised. Biomineralization in *S. silvestris* does not appear to be a calcium-directed cellular activity, but a consequence of its metabolism: As long as carbonate is produced from metabolic activity and soluble calcium is available, the mineral can form extracellularly, and this may or may not act as an effective calcium sink. Calcium detoxification therefore seems, at best, a possible side effect of calcium carbonate precipitation rather than MICP serving as a cellular function that evolved for this purpose. Consistent with this view, the experimentally evolved strains that tolerated a higher calcium level all shared mutations that affect metabolic regulation rather than in any recognizable calcium handling system. Such a concept of biomineralization being almost exclusively governed by metabolic carbonate release may also explain the diversity of non-ureolytic pathways such as denitrification and sulfur reduction, as they also produce carbonate as a byproduct (Seifan and Berenjian 2019). In addition, it may explain the wide taxonomic range of calcium carbonate biomineralization, which is found across phylogenetically distant bacteria, but also in archaea and eukaryotes like fungi and algae (Jantschke 2022). This has clear implications for biotechnological applications of non-ureolytic MICP: Strain engineering that only aims for growth at a high calcium concentration will be unlikely to improve precipitation yields unless high levels of carbonate release can be simultaneously ensured.

## Material & Methods

### Strains and growth conditions

All strains and plasmids used in this study are listed in Table S1. For routine growth, *Escherichia coli* strains were cultivated in lysogeny broth (LB) at 37°C with shaking (120 rpm). For plasmid selection, 100 µg ml^−1^ carbenicillin was added. Cells of the conjugation donor strain ST18 were additionally supplemented with 50 µg ml^−1^ 5-aminolevulinic acid (5-ALA).

*S. silvestris* was routinely cultivated in LB pH 8.2, adjusted with 20 mM Tris-HCl pH 9, at 30°C with shaking (120 rpm). For selecting successfully conjugated clones carrying the desired plasmid, LB pH 8.2 medium was supplemented with 2 µg ml^−1^ erythromycin. For physiological assays, *S. silvestris* was grown in yeast extract acetate (YA) medium containing 50 mM Tris-HCl pH 7.8, 0.2% w/v yeast extract, 0.5 mM MgSO_4_, 0.01 mM MnSO_4_ and 100 mM sodium acetate or as indicated. The biomineralization medium YAC (yeast extract, acetate, calcium) was based on YA medium and contained calcium acetate at indicated concentrations instead of sodium acetate.

### Plasmid construction

Genomic DNA of WT *S. silvestris* was used to amplify genomic regions of interest, unless otherwise stated. All generated plasmids are derivatives of pMAD-oriT (Seidel et al. 2025) or pSPARK (see below) and were constructed via Gibson Assembly as described (Seidel et al. 2026). Both vectors were linearized by PCR (pMAD-oriT with the primer pair SG1680 and SG1681, pSPARK with SG1807 and SG1808), followed by a DpnI digest to remove the template DNA. Successful assembly was verified by colony PCR (pMAD-oriT with the primer pair SG1540 and SG1541, pSPARK with SG2085 and SG2086), followed by sequencing of the insert.

pMSMAD17: Plasmid to delete *acsD* via double homologous recombination. The upstream fragment was amplified with the primers SG1828 and SG1829. The downstream fragment was amplified with the primers SG1830 and SG1831. Both fragments were then used for Gibson Assembly with linear pMAD-oriT.

pMSMAD18: Plasmid to delete *acsA* via double homologous recombination. The upstream fragment was amplified with the primers SG2073 and SG SG2074. The downstream fragment was amplified with the primers SG SG2075 and SG SG2076. Both fragments were then used for Gibson Assembly with linear pMAD-oriT.

pMSMAD19: Plasmid to delete *acs2* via double homologous recombination. The upstream fragment was amplified with the primers SG2067 and SG2068. The downstream fragment was amplified with the primers SG2069 and SG2070. Both fragments were then used for Gibson Assembly with linear pMAD-oriT.

pMSMAD22: Plasmid to delete *codY* via double homologous recombination. The upstream fragment was amplified with the primers SG2113 and SG2114. The downstream fragment was amplified with the primers SG2115 and SG2116. Both fragments were then used for Gibson Assembly with linear pMAD-oriT.

pMSMAD23: Plasmid to generate *codY*^G46S^ in the native locus. The upstream fragment was amplified with the primers SG2119 and SG2132. The downstream fragment was amplified with the primers SG2133 and SG2134. Both fragments were then used for Gibson Assembly with linear pMAD-oriT.

pMSMAD24: Plasmid to generate *codY*^N102K^ in the native locus. The upstream fragment was amplified with the primers SG2131 and SG2130. The downstream fragment was amplified with the primers SG2129 and SG2116. Both fragments were then used for Gibson Assembly with linear pMAD-oriT.

pMSMAD25: Plasmid to generate *codY*^S226T^ in the native locus. The fragment was amplified with the primers SG2119 and SG2116 from genomic DNA of EVO5 and then used for Gibson Assembly with linear pMAD-oriT.

pMSMAD26: Plasmid to delete *sat* via double homologous recombination. The upstream fragment was amplified with the primers SG2093 and SG2094. The downstream fragment was amplified with the primers SG2095 and SG2096. Both fragments were then used for Gibson Assembly with linear pMAD-oriT.

pSPARK: The empty reporter plasmid backbone was constructed from pMAD-oriT, which was first mutagenesized by QuikChange PCR with primers SG1759 and SG1761 to remove the internal BsaI recognition sites. Two inserts (A and B) were generated by BsaI restriction-ligation of three fragments each: Insert A comprised an *amy* upstream fragment (amplified from *S. silvestris* gDNA with SG1797 and SG1798), a kanamycin resistance cassette (amplified from pDG780 with SG1800 and SG1799), and a *lacZα* fragment (amplified from pUC19 with SG2042 and SG2043); Insert B comprised an *sfGFP* fragment (amplified from pHJS105 with SG2044 and SG1802), a terminator (amplified from pBS2E with SG1803 and SG1804), and an *amy* downstream fragment (amplified from *S. silvestris* gDNA with SG1805 and SG1806). The two inserts were then used for Gibson Assembly with linear BsaI-free pMAD-oriT.

pMSSPARK01: Transcriptional reporter fusion of P*_acsA_* to sfGFP. The respective promoter was amplified with the primers SG2081 and SG2082 and then used for Gibson Assembly with linear pSPARK.

pMSSPARK02: Transcriptional reporter fusion of P*_acs2_* to sfGFP. The respective promoter was amplified with the primers SG2083 and SG2084 and then used for Gibson Assembly with linear pSPARK.

pMSSPARK03: Transcriptional reporter fusion of P*_acsD_* to sfGFP. The respective promoter was amplified with the primers SG2079 and SG2080 and then used for Gibson Assembly with linear pSPARK.

pMSSPARK04: Transcriptional reporter fusion of P*_sat_* to sfGFP. The respective promoter was amplified with the primers SG2091 and SG2092 and then used for Gibson Assembly with linear pSPARK.

### Construction of in-frame DNA deletions and amino acid substitutions in *S. silvestris*

The constructed vectors were transferred into *S. silvestris* strains via conjugation, as described previously (Seidel et al. 2026).

In-frame gene deletions were obtained by double homologous recombination as described (Seidel et al. 2025). Briefly, an overnight culture was prepared in LB medium with erythromycin selection and grown at 30°C. The next day, 10 ml LB with erythromycin selection was inoculated to a starting OD_600_ of 0.1 and incubated at 30°C for 2 h, at which time the temperature was increased to 42°C for 5 h. Serial dilutions were then plated onto LB agar with erythromycin selection and incubated at 42°C for 24 h. Individual colonies were selected and used to inoculate 5 ml LB pH 8.2 without antibiotics and incubated overnight at 30 °C. The temperature was then increased to 42°C for 3 h. Serial dilutions were plated onto LB pH 8.2 agar without selection and incubated for 24 h at 42°C. Colonies were replica-patched onto erythromycin-containing and antibiotic-free plates. Erythromycin-sensitive clones were screened for gene deletion or amino acid substitution by PCR and sequencing of the product.

### Growth analysis

Growth behaviour was characterised in YA medium as described (Seidel et al. 2026). In short, tubes were inoculated with an overnight culture to an initial OD_600_ of 0.05 and incubated at 30 °C with shaking (120 rpm). The OD_600_ was measured every 30 min for 8 h using an Ultrospec 10 cell density meter (Biochrom). For growth rate analyses, the exponential growth phase was identified, and the growth rate was calculated by fitting the data with the exponential growth equation using GraphPad Prism 10. The AUC was calculated by trapezoidal integration of the entire growth curve using the same software.

### MICP assay

Calcium carbonate precipitation was analyzed by measuring the remaining soluble calcium during the experiment as well as the dry weight of the precipitate at the end, as described (Seidel et al. 2025). Briefly, overnight cultures grown in LB medium were used to inoculate 20 ml YAC media to an initial OD_600_ of 0.02. The cultures were incubated at 30°C with shaking at 120 rpm.

For determining the soluble calcium concentration, samples were taken at the indicated time points and centrifuged at full speed for 1 min. 500 µl of sample were then mixed with 2 ml of Patton-Reeder’s solution (0.105 mM calconcarboxylic acid in 0.73 M NaOH). By titrating with 25 mM EDTA until the sample changed colour, the concentration of EDTA-complexed calcium was calculated in a 1:1 molar ratio.

At the end of the experiment, the precipitate was separated from the bacterial solution by centrifugation at 400 x *g* for 5 min. The pellet was repeatedly washed with distilled water until the supernatant remained clear, and all remaining cells were washed off. The precipitate was dried at 60°C for four days. The amount of precipitate was determined by calculating the difference in weight of the centrifuge tubes before the experiment and after drying the precipitate. The concentration of precipitated calcium carbonate in the original culture was calculated from the weight of the precipitate, molecular mass of CaCO_3_ and the harvested culture volume.

### Flow cytometry

Flow cytometry was performed as described, using an Attune NxT Flow cytometer (Invitrogen) equipped with a 488-nm laser (Seidel et al. 2026). The strains were analyzed in the exponential and stationary growth phase. For exponential phase, 3 ml of YA medium was inoculated from an overnight culture in YA medium to a starting OD_600_ of 0.05 and incubated at 30°C with shaking (120 rpm). Cells were analyzed at OD_600_ ∼ 0.5. For stationary phase cells, 5 ml of YA medium was inoculated in from an overnight culture to a starting OD_600_ of 0.05 and incubated at 30°C with shaking (120 rpm) for at least 18 h.

### RNA-sequencing

The experiment was performed with WT *S. silvestris* cells in biological triplicates. Four 10 ml YA (200 mM sodium acetate) cultures were inoculated from three independent overnight cultures to an OD_600_ of 0.05 and grown at 30°C to mid-exponential phase. Then, each culture was split into two 10 ml YA (200 mM sodium acetate) cultures, diluted in fresh medium to an OD_600_ of 0.2 and incubated as before. After 15 min, one culture per replicate was supplemented with 75 mM calcium nitrate, while the remaining culture received an equal volume of sterile water, and was grown for another 15 min. For each replicate, the untreated and treated cultures were each poured into 5 ml ice-cold killing buffer (20 mM Tris-HCl pH 7.8, 5 mM MgCl_2_, 20 mM NaN_3_). After centrifugation for 5 min at 3500 rpm and 4°C, the supernatants were discarded, and the pellets were resuspended in MilliQ water, transferred to Eppendorf tubes, and centrifuged for 1 min at 6200 x *g* and 4°C. After discarding the supernatant, the pellets were snap-frozen in liquid nitrogen and stored at –80°C. RNA isolation, sequencing and analysis were performed by Novogene (Munich, Germany). The data set was deposited at ArrayExpress under the accession number E-MTAB-18065.

### Experimental evolution and whole genome sequencing

Five independent single colonies of WT *S. silvestris* were used to inoculate 5 ml YA (200 mM sodium acetate) overnight cultures, grown at 30°C with shaking (120 rpm). Each overnight culture was used to inoculate a 3 ml YAC (100 mM calcium acetate) culture at a starting OD_600_ of 0.05 and grown at 30°C with shaking until dense. A fresh YAC culture (same concentration of calcium acetate as previously) was then inoculated from the previous culture to an OD₆₀₀ of 0.05 and grown under the same conditions. This passaging was repeated three times per calcium concentration, then the calcium acetate concentration was increased by 50–100 mM and the cycle was repeated. Evolution was continued until all five independent lineages grew in YAC containing 600 mM calcium acetate. Attempts at evolving the cultures to higher concentrations were not successful.

Whole genome sequencing and analyses of mutations (SNP and Indels) were performed by MicrobesNG (Birmingham, UK). For this, the respective strains were grown overnight in LB pH 8.2 at 30°C with shaking (120 rpm). Then, a culture volume corresponding to 1 ml of OD_600_ of 10 was harvested by centrifugation and resuspended in the provided inactivation buffer, according to the instructions of the provider.

### Computational analyses and use of AI

The genomic information for *S. silvestris* was obtained from GenBank (accession number JBFEAN000000000), while the protein sequence of CodY from *B. subtilis* was retrieved from UniProt (accession number P39779). A pairwise alignment of CodY of *B. subtilis* and *S. silvestris* was conducted with EMBOSS Needle (Madeira et al. 2024). Protein domains were determined by HMMER scan (Rajković et al. 2026). Protein structures were predicted with AlphaFold 3 using default settings (Abramson et al. 2024). Chimaera X (Pettersen et al. 2021) was used to visualize structures and generate overlays between the predicted structures of *S. silvestris* and *B. subtilis* CodY proteins.

DeepSeek V4.1 Flash (AI chat hosted at Johannes Gutenberg-University Mainz, 2026) was used for language editing of the manuscript text.

## Acknowledgements

We thank Sophie Gieß for expert assistance with the flow cytometry measurements and Elke Linden for technical support. We also thank our former students Lea Schmidt, Smilla Eckert, Daniel Haydo and Yulisa Viveros Correa for their excellent preliminary work and strain construction during their undergraduate thesis projects, which provided the foundation for this study.

## Ethical approval

No ethical approval was required for this work.

