## Supplemental tables and figures for "Calcium stress during non-ureolytic biomineralization drives metabolic adjustments rather than detoxification in *Solibacillus silvestris*"

### Supplement


**Table S1.** Strains, vectors and plasmids used in this study.

**Table S2.** Oligonucleotides used in this study.

**Table S3.** Stress-response genes ranked among the top 60 most upregulated genes in the RNAseq experiment.

**Table S4.** Upregulated ion transporters in the RNAseq experiment.

**Table S5.** Experimental numerical data available as separate Excel file.

**Figure S1.** Growth curve of cells supplemented with different amounts of calcium nitrate.

**Figure S2.** Volcano plot of differential gene expression of *S. silvestris* upon calcium exposure.

**Figure S3.** Representative growth curves of deletion mutants lacking the indicated acetate-activating enzymes

**Figure S4.** Gating strategy for flow cytometric analysis of sfGFP fluorescence, regulated by various promoters.

**Figure S5.** Representative growth curves of WT and the experimentally evolved strains.

**Figure S6.** Structural comparison of CodY with the variants obtained from directed evolution.

**References**

**Table S1.** Strains, vectors and plasmids used in this study

| Strains | Characteristic | Source |
| --- | --- | --- |
| *E. coli* ST18 | *RP4-2(Km::Tn7,Tc::Mu-1) pro-82* λpir *recA1 endA1 thiE1 hsdR17 creC510* Δ*hemA* | (Thoma and Schobert 2009) |
| *S. silvestris* CGN12 | WT; DSM 118344 | (Reeksting et al. 2020) |
| SGB1112 | *S. silvestris*; pMAD-oriT-*sfGFP* | (Seidel et al. 2026) |
| SGB1118 | *S. silvestris*; Δ*acsD* | This study |
| SGB1127 | *S. silvestris*; Δ*acsA* | |
| SGB1137 | *S. silvestris*; pSPARK-$P_{acsD}$ | |
| SGB1138 | *S. silvestris*; pSPARK-$P_{acsA}$ | |
| SGB1139 | *S. silvestris*; pSPARK--$P_{acs2}$ | |
| SGB1140 | *S. silvestris*; Δ*acs2* | |
| SGB1146 | *S. silvestris*; Δ*acsA* Δ*acs2* | |
| SGB1149 | *S. silvestris*; pSPARK-$P_{sat}$ | |
| SGB1150 | *S. silvestris*; Δ*sat* | |
| SGB1154 | *S. silvestris*; Δ*acsA* Δ*acs2* Δ*sat* | |
| SGB1155 | *S. silvestris*; Δ*acsA* Δ*acs2* pSPARK-$P_{sat}$ | |
| SGB1156 | *S. silvestris*; $codY^{S226T}$ pSPARK-$P_{acsA}$ | |
| EVO1 | *S. silvestris*; refer to Table 1 for genotypes | |
| EVO2 | | |
| EVO3 | | |
| EVO4 | | |
| EVO5 | | |
| Vectors | | |
| pBS2E | Contains genetic sequence for a terminator | (Radeck et al. 2013) |
| pDG780 | Contains genetic sequence for kanamycin cassette | (Guérout-Fleury et al. 1995) |
| pHJS105 | Contains genetic sequence for monomeric superfolder GFP | (Gamba et al. 2015) |
| pMAD-oriT | Temperature sensitive *ori*; $ery^R$; *oriT* for conjugation into *S. silvestris* | (Seidel et al. 2025) |
| pUC19 | Contains genetic sequence for *lacZα* | (Norrander et al. 1983) |
| pSPARK | *sfGFP* reporter plasmid, replicates extrachromosomally or integrates into *amy* locus of *S. silvestris* | This study |
| Plasmids | | |
| pMSMAD17 | Δ*acs* gene deletion; $ery^R$; upstream flank, truncated *acs* and downstream flank | This study |
| pMSMAD18 | Δ*acsA* gene deletion; $ery^R$; upstream flank, truncated *acsA* and downstream flank | This study |
| pMSMAD19 | Δ*acs2* gene deletion; $ery^R$; upstream flank, truncated *acs2* and downstream flank | This study |
| pMSMAD22 | Δ*codY* gene deletion; $ery^R$; upstream flank, truncated *codY* and downstream flank | This study |
| pMSMAD23 | Allelic substitution of *codY* to $codY^{N102K}$; $ery^R$; upstream flank, $codY^{N102K}$ and downstream flank | This study |
| pMSMAD24 | Allelic substitution of *codY* to $codY^{G46S}$; $ery^R$; upstream flank, $codY^{G46S}$ and downstream flank | This study |
| pMSMAD25 | Allelic substitution of *codY* to $codY^{S226T}$; $ery^R$; upstream flank, $codY^{S226T}$ and downstream flank | This study |
| pMSMAD26 | Δ*sat* gene deletion; $ery^R$; $kan^R$; upstream flank, truncated *sat* and downstream flank | This study |
| pMSSPARK01 | Reporter plasmid; $ery^R$; $kan^R$; *sfGFP* under control of $P_{acsA}$ promoter from *S. silvestris* | This study |
| pMSSPARK02 | Reporter plasmid; $ery^R$; $kan^R$; *sfGFP* under control of $P_{acs2}$ promoter from *S. silvestris* | This study |

| | | |
|---|---|---|
| pMSSPARK03 | Reporter plasmid; $ery^R$; $kan^R$; *sfGFP* under control of $P_{acsD}$ promoter from *S. silvestris* | This study |
| pMSSPARK04 | Reporter plasmid; $ery^R$; $kan^R$; *sfGFP* under control of $P_{sat}$ promoter from *S. silvestris* | This study |

**Table S2.** Oligonucleotides used in this study

| **Primer** | Sequence 5'-3'[a] |
|---|---|
| **Construction of pSPARK** | |
| SG1759 | ctgataaatctggagccggtgagcgtgggtcccgcggtatcattgcagcac |
| SG1761 | cacgctcaccggctccag |
| SG1797 | gcatgccatggtacccgggagctcgaattcccggcccatcgttctacatttc |
| SG1799 | gta*ggtctc*a**ctcc**gaaccatttgaggtgatagg |
| SG1800 | gta*ggtctc*a**cagc**cgatacaaattcctcgtaggcgc |
| SG2042 | tcg**ggag**t*gagacc*gtagcggccgcgaagacacgtcacagcttgtctgtaagcgg |
| SG2043 | ctttgctcatactagttactagcattagagaccgcagctggcacgacag |
| SG2044 | tgcggtctctaatgctagtaactagtatgagcaaaggagaag |
| SG1802 | cga*ggtctc*g**aagc**ttatttgtagagctcatccatgccatg |
| SG1803 | cat*ggtctc*a**gctt**taacgctgatagtgctagtgtagatcg |
| SG1804 | ctc*ggtctc*a**agcg**tataaacgcagaaaggcccacc |
| SG1805 | gta*ggtctc*a**cgct**gcaggtgcttatacaattgcgaatg |
| SG1806 | atcctgtatatcgtgcgggatccatatgacttattgtgctgaattctcggcacg |
| **Construction of pMSMAD17** | |
| SG1828 | gcatgccatggtacccgggagctcgaattcgcgggcatgggctaaataatcg |
| SG1829 | tacatttcgagtcatttgcattcctcctaa |
| SG1830 | ttaggaggaatgcaaatgactcgaaatgtagaattgattggaggataaagcgatggag |
| SG1831 | atcctgtatatcgtgcgggatccatatgacgctagtgcagcccgtgc |
| SG1826 | gcactatcatccggcacgatttaac |
| SG1827 | tcacaactttaggccgaacccc |
| **Construction of pMSMAD18** | |
| SG2073 | gcatgccatggtacccgggagctcgaattcggcatcataaatcgtagagtcggg |
| SG2074 | ctcttccattgttgacgttttcatccccatgaaaaatccc |
| SG2075 | atggggatgaaaacgtcaacaatggaagagtaactttaaatggca |
| SG2076 | atcctgtatatcgtgcgggatccatatgacgaatcacccggacaaatgggtg |
| SG2077 | gatgccgaccagtttgccg |
| SG2078 | gaccggccgctcctttaac |
| **Construction of pMSMAD19** | |
| SG2067 | gcatgccatggtacccgggagctcgaattccggtgcaaatattcgcctgc |
| SG2068 | gcaattcttgattttcattcatttttaatactcccctttg |
| SG2069 | ggggagtattaaaaatgaatgaaaatcaagaattgcgtgtaaagtaagggaaatacc |
| SG2070 | atcctgtatatcgtgcgggatccatatgaccgcctaatacacggccatcc |
| **Construction of pMSMAD22** | |
| SG2113 | gcatgccatggtacccgggagctcgaattcgaaatgctgttcggacaaaaagagtc |
| SG2114 | cttcattttaatttctgttaataaattcatttctgtttcctcctacgg |
| SG2115 | atgaatttattaacagaaattaaaatgaagtaagagatattcacaaacagca |
| SG2116 | atcctgtatatcgtgcgggatccatatgacctgtgtcgttaatgcagaagctgt |
| SG2117 | gagtaaaggatcaggcggagc |
| SG2118 | ccattctccatttacttgcttcgc |
| **Construction of pMSMAD23** | |
| SG2119 | gcatgccatggtacccgggagctcgaattcagcaatgggtaacaatagaagtaacgg |
| SG2132 | gccaagcaacttTGAtttacggcttacgataaagacgttac |

| | |
|---|---|
| SG2133 | atcgtaagccgtaaaTCAaagttgcttggcatttc |
| SG2134 | atcctgtatatcgtgcgggatccatatgacctatctggaagaaatactatttaattccttaaacatcatac |
| **Construction of pMSMAD24** | |
| SG2131 | gcatgccatggtacccgggagctcgaattcgatgcaatgcctggtatgaatatgg |
| SG2130 | ccagatgcaaataggtctttTTTttccactgggaatgcag |
| SG2129 | agtggaaAAAaaagacctatttgcatctggtttaacaac |
| SG2116 | Atcctgtatatcgtgcgggatccatatgacctgtgtcgttaatgcagaagctgt |
| **Construction of pMSMAD25** | |
| SG2119 | gcatgccatggtacccgggagctcgaattcagcaatgggtaacaatagaagtaacgg |
| SG2116 | atcctgtatatcgtgcgggatccatatgacctgtgtcgttaatgcagaagctgt |
| **Construction of pMSMAD26** | |
| SG2093 | gcatgccatggtacccgggagctcgaattcgggtatatcaataaacggaagtagcaaact |
| SG2094 | gtgtttaattttgtctaaatcttttcccattaacaatcacccca |
| SG2095 | atgggaaaagatttagacaaaattaaacactaatggataaacagacaaagg |
| SG2096 | atcctgtatatcgtgcgggatccatatgacgtatttaatgcagaaccgtggaatgac |
| SG2097 | gaaacagtcatcaacacgtaaaagttttc |
| SG2098 | ctttaaaaggagcgattcatagtggaac |
| **Construction of pMSSPARK01** | |
| SG2081 | tataatcttacctatcacctcaaatggttcggatcctctaaaagcaggaatgacttc |
| SG2082 | tccagtgaaaagttcttctcctttgctcatccccatgaaaaatcccctttcattaaaaac |
| **Construction of pMSSPARK02** | |
| SG2083 | tataatcttacctatcacctcaaatggttcggcaaacaacaacagctcaaaca |
| SG2084 | tccagtgaaaagttcttctcctttgctcatttttaatactcccctttgtttaaaaaaaatgagcc |
| **Construction of pMSSPARK03** | |
| SG2079 | tataatcttacctatcacctcaaatggttcctagtaaggatatgcagagcagtctcc |
| SG2080 | tccagtgaaaagttcttctcctttgctcatttgcattcctcctaaaatgtttttagatgattc |
| **Construction of pMSSPARK04** | |
| SG2091 | tataatcttacctatcacctcaaatggttcggcacgatatgctgataagttcg |
| SG2092 | tccagtgaaaagttcttctcctttgctcattaacaatcaccccaaaataatatttttagttcg |
| ***codY* flanking primers** | |
| SG2071 | cgatagtccagttgccggttac |
| SG2072 | ggacaatacttcagactcagcagatg |
| **pMAD-oriT cloning & check primers** | |
| SG1540 | gctaatgttacgttacacattaactagacag |
| SG1541 | gtctacacgaaccctttggc |
| SG1680 | gtcatatggatcccgcacgatatacaggattttgcc |
| SG1681 | gaattcgagctcccgggtaccatggc |
| **pSPARK cloning & check primers** | |
| SG1807 | gaaccatttgaggtgataggtaagattataccg |
| SG1808 | atgagcaaaggagaagaacttttcact |
| SG2085 | ggtagctttttaaatatggcgcttcatag |
| SG2086 | gtgcccattaacatcaccatctaattc |

[a] overhangs for Gibson Assembly underlined, BsaI restriction sites in italics, BsaI-created overhangs in bold

**Table S3.** Stress-response genes ranked among the top 60 most upregulated genes in the RNAseq experiment.

| Rank | Gene locus | $\log_2$(Fold Change) | -log(*p*adj) | Description |
| --- | --- | --- | --- | --- |
| #11 | AB1K09_02005 | 7,18369141 | 83,863404 | GlsB/YeaQ/YmgE family stress response membrane protein |
| #18 | AB1K09_01025 | 6,96213806 | 76,7933428 | general stress protein |
| #37 | AB1K09_01030 | 6,33086915 | 163,081295 | general stress protein |
| #48 | AB1K09_00425 | 6,1265955 | 67,4320201 | 50S ribosomal protein L25/general stress protein Ctc |
| #57 | AB1K09_02100 | 5,90312547 | 49,7659998 | general stress protein |
| #59 | AB1K09_06110 | 5,8943666 | 111,303549 | general stress protein |

**Table S4.** Upregulated ion transporters in the RNAseq experiment.

| Gene locus | Trivial name | $\log_2$(Fold Change) | -log(*p*adj) | Description |
| --- | --- | --- | --- | --- |
| AB1K09_00810 | | 0,96702482 | 5,371556 | Na+/H+ antiporter subunit E |
| AB1K09_00815 | | 1,12761109 | 6,50641347 | Na(+)/H(+) antiporter subunit F1 |
| AB1K09_00820 | | 1,12732073 | 8,18576706 | Na+/H+ antiporter subunit G |
| AB1K09_00890 | *yloB* | 3,06655914 | 19,0535257 | cation-translocating P-type ATPase |
| AB1K09_02495 | | 3,11962061 | 20,6654476 | alanine/glycine:cation symporter family protein |
| AB1K09_03715 | *mgtE* | 2,20237511 | 23,7916012 | magnesium transporter |
| AB1K09_03875 | | 0,90186306 | 5,01788503 | TrkH family potassium uptake protein |
| AB1K09_04050 | | 0,871311 | 2,53189123 | TrkA family potassium uptake protein |
| AB1K09_09290 | | 1,53885468 | 8,33750347 | cation diffusion facilitator family transporter |
| AB1K09_10700 | | 0,95779723 | 3,24569351 | cation transporter |
| AB1K09_13770 | | 0,54940129 | 1,55160996 | TrkA C-terminal domain-containing protein |
| AB1K09_14685 | | 4,87237082 | 81,4139705 | cation diffusion facilitator family transporter |
| AB1K09_18775 | | 2,12494943 | 1,73024583 | ZIP family metal transporter |

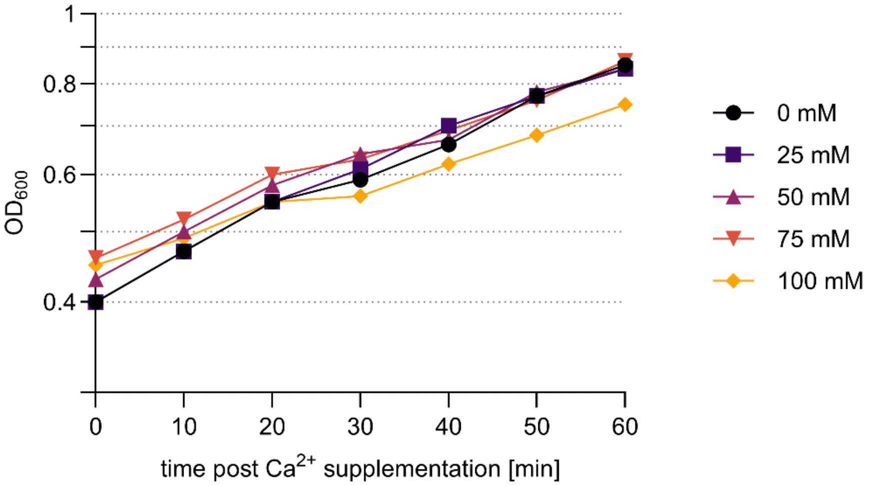


**Figure S1. Growth curve of cells supplemented with different amounts of calcium nitrate.** Cells were grown in YA medium to mid-exponential phase, then diluted to $OD_{600}$ of 0.2 and grown for an additional 30 min. Then, the indicated amount of calcium nitrate was added and growth was measured every 10 min for 60 min.

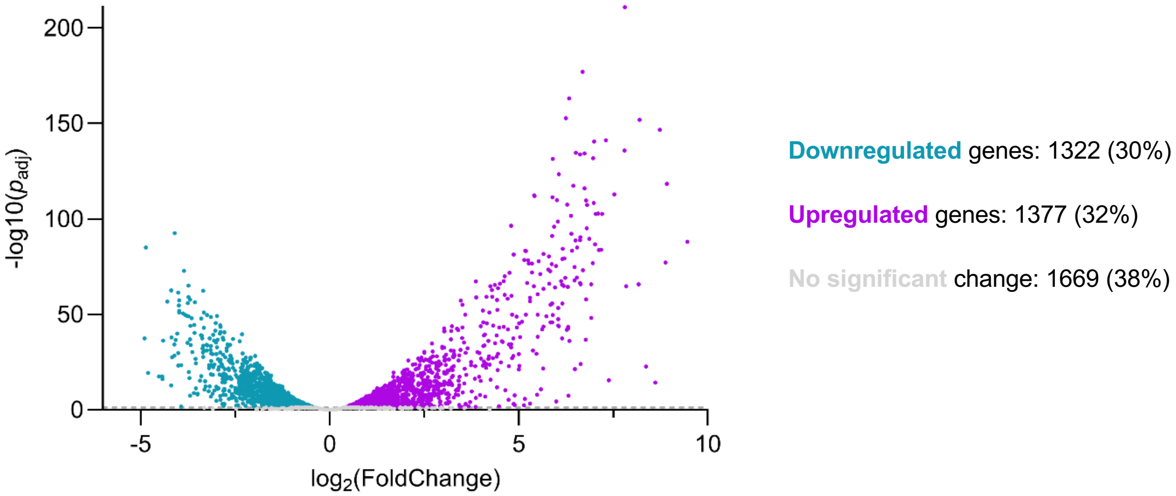


**Figure S2. Volcano plot of differential gene expression of *S. silvestris* upon calcium exposure.** RNA-seq was performed on cells treated with 75 mM calcium nitrate for 15 min and compared to untreated controls. The volcano plot displays $-log_{10}$(adjusted p-value) vs. $log_2$(fold change); significantly different regulated genes (adjusted p-value < 0.05; dashed gray line) are highlighted in teal (down) and purple (up). Among the top 50 most upregulated genes, six stress response protein encoding genes are labelled in black.

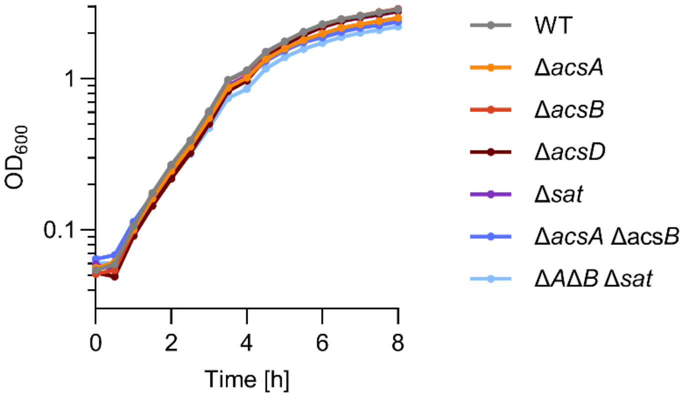


**Figure S3. Representative growth curves of deletion mutants lacking the indicated acetate-activating enzymes.** YA medium was inoculated with the indicated strain and grown for 8 h, with $OD_{600}$ being measured every 30 min.

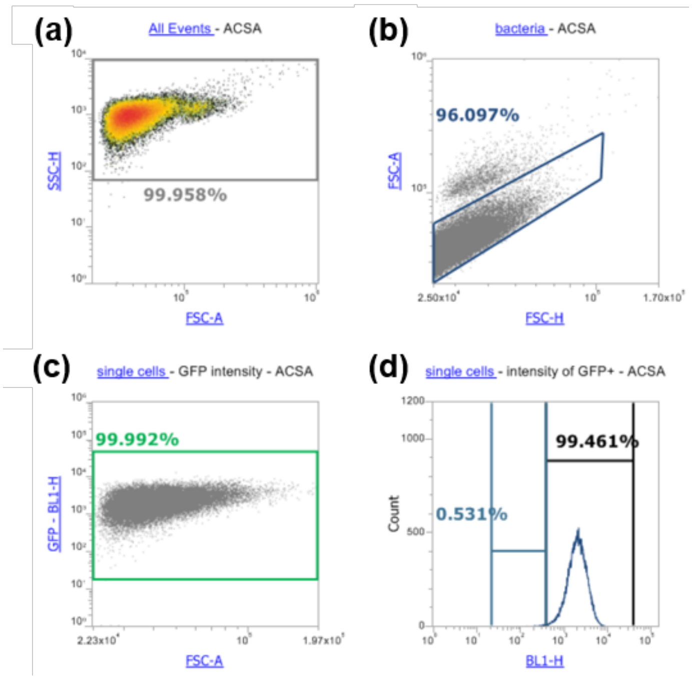


**Figure S4. Gating strategy for flow cytometric analysis of sfGFP fluorescence, regulated by various promoters.** Representative gating workflow for detecting single cells of strain SGB1138 producing sfGFP under the control of $P_{acsA}$. (a) Bacterial cells were distinguished from debris based on forward scatter (FSC) and side scatter (SSC). (b) Single cells were identified using FSC-A versus FSC-H. (c) GFP signal was measured in channel BL1 and GFP+ cells were identified using a threshold set using the promoter-less control strain SGB1112 as negative control. (d) GFP+ cells were further subdivided into two fluorescence intensity levels (low, high).

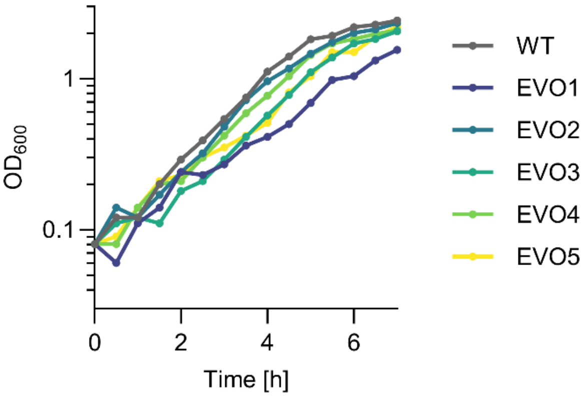


**Figure S5. Representative growth curves of WT and the experimentally evolved strains.** YA medium was inoculated with the indicated strain and grown for 7 h, with $OD_{600}$ being measured every 30 min.

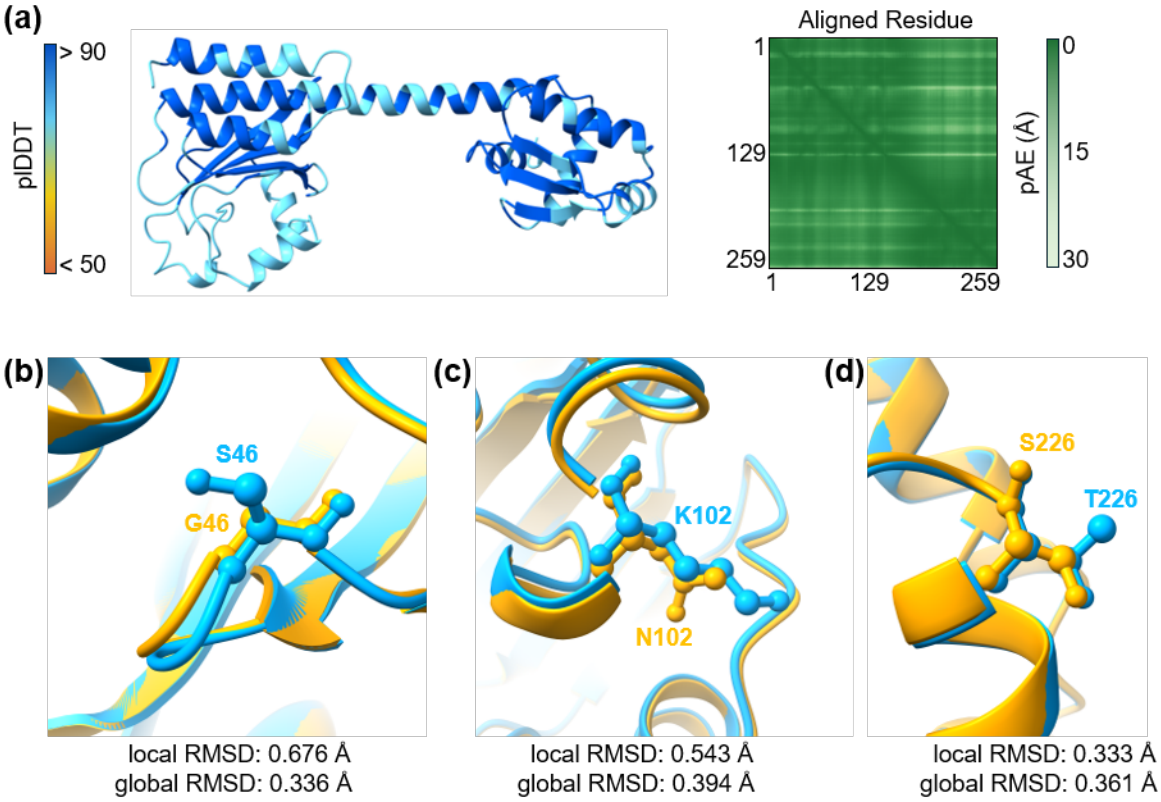


**Figure S6. Structural comparison of CodY with the variants obtained from directed evolution.** ).(a) pLDDT and pAE plots for the AlphaFold3 model of CodY from *S. silvestris*. Structure prediction was generated by AlphaFold3 (Abramson et al. 2024) and visualized using ChimeraX (Meng et al. 2023). (b-d) Close up view on the mutated (blue) superimposed to the WT (orange) residue, shown as ball sticks. Local RMSD value of the two residues and global RMSD value of the entire structures are listed below the illustration.
